# BioTerm-Bench: A Harbor-Compatible Benchmark for Tracking Open-Model Progress on Terminal Bioinformatics Tasks

**DOI:** 10.64898/2026.12.20.775510

**Authors:** Anna Molíková, David Kouřil, Vojtěch Bystrý, Petr Šimeček

## Abstract

Can a language model help with your everyday bioinformatics and statistical genetics analyses? For a surprising range of routine tasks, the answer is already yes. And increasingly, a small, open-weight model running on ordinary hardware is enough. To measure how reliably language models can assist with these analyses, we developed BioTerm-Bench, a collection of 55 command-line tasks ranging from converting genome annotations and normalising gene expression counts to testing genetic associations and calculating polygenic scores. An agent gives each language model the tools to inspect files, run commands and correct mistakes. The resulting files are automatically checked against reference solutions. We tested 45 hosted configurations. Release date explained more of the variation in success than model size (82% versus 21%). Among models with up to 40 billion parameters, the median pass rate rose from 14.5% for 2025 releases to 81.3% for 2026 releases. Devstral Small 2507 passed 16.1% of attempts and its December successor, Devstral Small 2, passed 67.6%. In 2026, one deployment of Qwen3.8-27B passed 95.9%. On a laptop, four-bit Inkling 2 Mini completed 48 of 55 tasks when failed tasks were rerun once with up to 60 minutes. Tasks that require inference from sequencing reads or assemblies remained difficult even for the strongest models: among the eight hosted configurations with pass rates above 95%, estimating genome properties from reads and detecting structural variants in a draft assembly accounted for 61% of all failures. Human genomic data are often analysed in trusted research environments (TREs) that block outbound connections, so an agent can be used there only if its language model also runs inside. These results show which routine analyses are already candidates for delegation to such an agent and provide a baseline for tracking future models.

## 1 INTRODUCTION

Much of bioinformatics is careful data handling rather than discovery: converting exon coordinates from GTF to BED, checking whether a BAM file is sorted by coordinate, extracting allele frequencies from a VCF or normalising read counts to transcripts per million. This work is precisely specified, tedious and easy to get subtly wrong. If an exon starts at position 101 in a GTF file, its start in BED should be 100. Both values can pass unnoticed through the rest of the pipeline. In this paper, we ask where a large language model (LLM) agent can help with this work and how often it gets the answer right.

Several benchmarks have recently been developed to evaluate LLMs and LLM agents in bioinformatics. They differ substantially in what they ask a model to do and how they assess its success. Some evaluate the ability to write correct code, others test whether an agent can execute an entire bioinformatics pipeline, and still others ask whether it can draw biologically meaningful conclusions from experimental data. These are distinct, although complementary, capabilities.

At the level of a single function, BioCoder runs generated code and a reference implementation on the same inputs and compares their behaviour (Tang et al., 2024). At the workflow level, BioFlowBench uses compact synthetic datasets to test whether agents can correctly assemble a pipeline and run it efficiently (Hou et al., 2026). BioAgent Bench tests the robustness of complete pipelines by introducing corrupted inputs or misleading files. An LLM grades how far the analysis progressed and whether the result is valid (Fa et al., 2026). OmicsBench follows an analysis across successive requests. Each step has an answer key, making it possible to measure how errors propagate and whether feedback helps an agent recover (Shaked and Nagisetty, 2026).

Other benchmarks focus on biological interpretation. BixBench asks agents to explore real biological datasets and answer open-ended questions about their findings (Mitchener et al., 2025). BAISBench tests whether agents can assign cell types in agreement with experts and answer multiple-choice questions about the findings of published single-cell studies (Luo et al., 2026).

To evaluate agents on the routine work that precedes interpretation, we took inspiration from Terminal-Bench (Merrill et al., 2026). In Terminal-Bench, an agent connects an LLM to a working command line. The agent executes the model’s commands and returns their output, so the model can inspect unfamiliar files, diagnose errors and try again. The automated tests then check the result. This approach suits bioinformatics because much of the work is defined by its output: each step must produce a file in the precise format that the next tool expects. Correctness can therefore be checked on the file itself, whatever method produced it. In the exon example, a single shell command and a Python script can produce equally valid BED files. A test that compares every interval with a reference accepts either solution and detects a one-base error even when the command is run successfully.

Terminal-Bench-Science applies this approach to research workflows across many disciplines (Terminal-Bench-Science Team, 2026). Its average score, however, says little about any single analysis step. In complex trait studies, one such step is allele harmonisation, where a small error can change the result. If a scoring file gives a weight to one allele but the target cohort records the dosage of the other, applying the weight directly reverses that variant’s contribution to the polygenic score.

It also matters where the analysis runs. Access agreements often prevent individual-level genotypes from leaving the institution that holds them (Gaye et al., 2014; National Institutes of Health, 2025), so sending them to an external service may not be allowed. Can a model running on the institution’s own hardware harmonise alleles and calculate a polygenic score, and finish in time? A success with a large commercial model accessed through an API does not answer this question.

We developed BioTerm-Bench, a benchmark for LLM agents on routine command-line bioinformatics analyses, so that laboratories can test the tasks they perform most often on the hardware they have. Each of its 55 tasks can be run independently, with fixed input files, a time limit and a local program that checks the output against a reference. Three tasks address common steps in complex trait studies. They ask the agent to project study samples onto reference principal components, test genetic associations while adjusting for covariates, and calculate the additional variation in a trait explained by a polygenic score. The fixed checks let us compare successive generations of models, examine the roles of release date and model size, and identify tasks on which even strong models remain unreliable. Finally, we asked whether an agent could complete these analyses on a laptop with both the model and the bioinformatics tools running locally.

## 2 MATERIALS AND METHODS

### 2.1 What constitutes a completed task?

BioTerm-Bench adapts the interactive approach of Terminal-Bench (Merrill et al., 2026) to bioinformatics and comprises 55 separately graded tasks. Using Harbor 0.25.0, an open-source framework for running agent evaluations, we start a fresh Linux environment for each trial, supply the instructions and input files, and call the verifier at the end. We connect the language model to this environment with Terminus-2, the reference agent of Terminal-Bench. The agent sends commands to the shell and returns their output to the model, which can inspect data, write scripts, and correct errors within the time limit. The verifier then compares the files left by the agent with task-specific expectations.

For the exon example, the input is a chromosome 22 annotation in Gene Transfer Format (GTF). The output must contain one BED record for every exon, retaining duplicate records, gene identifiers and strand. GTF counts the first base as one and includes both ends. BED counts from zero and excludes the right endpoint. A correct conversion therefore subtracts one from each start and leaves the end unchanged. The verifier checks the sorted records against the reference.

### 2.2 What the tasks measure

During initial development, we selected 50 tasks from a larger pool using pilot estimates of difficulty and information. We limited overlap between closely related tasks and ensured coverage of six domains. These were alignment and read processing (8), annotation and genomic intervals (8), quality control (6), RNA sequencing and gene expression (8), sequence search and comparative genomics (10), and variant and population genetics (10).

The grading criteria reflect the details that matter for each analysis. For example, omitting positions with no reads inflates mean coverage. Normalising expression counts to transcripts per million (TPM) requires scaling by gene length and then by the sample total of the length-adjusted counts. The differential expression task requires a batch-adjusted comparison of treated and control samples and a ranked table of protein-coding genes. A task on Mendelian inheritance asks the agent to count autosomal sites where a child could not have inherited one allele from each parent. The grader checks both the number of violations and the number of eligible sites after excluding missing genotypes.

We later developed five more challenging tasks, bringing the total to 55. Two focus on genome analysis. The remaining three cover statistical genetics, specifically reference-panel projection, genome-wide association analysis (GWAS) and polygenic scoring.

### 2.3 Examples of task design and grading in statistical genetics

We use the three statistical genetics tasks to illustrate how we designed tests for errors that can go unnoticed in complex trait studies (Marees et al., 2018; Choi et al., 2020). For example, switching which allele is counted at a biallelic site in a GWAS changes the sign of the estimated effect but leaves the two-sided *p*-value unchanged. A grader that checked only the significance of the association would miss the error.

We generated synthetic genotypes and phenotypes with fixed random seeds. We screened ten candidate tasks with three models and selected one per analysis, favouring tasks that distinguished levels of performance. Each task specifies the intended analysis so that the test concerns its implementation. We checked each grader against a reference solution and deliberately flawed alternatives.

#### Reference projection

The study and reference files use different variant identifiers and sometimes reverse the reference and alternate alleles. The agent must align the dosages, estimate principal components from the reference panel alone, project the study samples using the reference allele frequencies and assign each sample to the nearest population centroid. The grader checks absolute correlations with reference coordinates and agreement of assignments. Correlation accommodates arbitrary component signs but also tolerates changes of scale. Projection shrinkage in real genotype panels (Privé et al., 2020) illustrates why a high correlation alone would be insufficient.

#### Association analysis

The genotype, phenotype and covariate files contain different subsets of samples in different orders. The agent must recognise missing traits, apply a rank-based inverse normal transformation and fit a regression for each variant, adjusting for age, sex, batch and population structure. It must report effects for the minor allele. When the alternate allele is more frequent, the sign of its estimated effect must be reversed. The grader checks the lead variant and the same 29 of the 1,500 table rows in every attempt, including the planted signals. The agent did not know which rows were checked, and each was compared on six values, so systematic errors such as a wrong covariate set or allele coding would be detected; errors confined to a few unchecked rows would not.

#### Polygenic scoring

The agent must match effect estimates to target genotypes by genomic position, resolve strand and allele differences and discard ambiguous variants. It must return the variants used, a score for every individual and the gain in explained variance when the score is added to a model containing age, sex and principal components. The grader checks the full variant set and individual scores as well as the change in ordinary *R*^2^. This last quantity measures improvement over the supplied covariates in the target sample.

### 2.4 Model selection and execution

We conducted the experiments in November and December 2026 using the CERIT-SC Kubernetes cluster at Masaryk University in Brno. For each hosted trial, the agent ran the commands in a fresh container on the cluster. To obtain the model’s next command, the agent sent the task instructions and terminal output to an OpenAI-compatible API endpoint.

Each combination of a model and a service counted as one configuration. We accessed the models in three ways:

#### National LLM service

For 10 configurations, we used the national LLM service that CERIT-SC operates for the Czech academic community as part of e-INFRA CZ (e-INFRA CZ, 2026).

#### Existing commercial services

For 27 configurations, we connected to providers that already hosted the models. We routed requests through Hugging Face Inference Providers for 19 configurations and through OpenRouter for eight.

#### Our own deployments

For the remaining eight configurations, we used Hugging Face Inference Endpoints to start a model server on a dedicated GPU selected for each model. This allowed us to include older models for which we could no longer find a provider.

We included older large models alongside recent small models to help distinguish the effects of model size and release date. We approximated release dates using the first OpenRouter listing or the creation date of the model’s Hugging Face repository. We measured size by the total number of parameters, including those inactive for a given token in mixture-of-experts models.

Time limits were 10, 15 or 20 minutes per task. We scheduled four attempts per task for the initial 14 configurations and added repeats in stages for the others. Supplementary Tables S1 and S2 give the number of attempts and the computing resources used for each model.

To test whether a bioinformatics agent could complete routine analyses on a laptop, we ran a four-bit version of Inkling 2 Mini on a MacBook Air with an Apple M4 chip and 32 GB of unified memory. Both the language model and the bioinformatics tools ran locally. To allow for slower inference, we made one attempt per task within the standard time limit and reran each task that failed once with a 60-minute limit.

### 2.5 Scoring and exclusions

The primary outcome for each configuration was the fraction of counted attempts that passed. Each attempt contributed once, including repeats. To assess repeatability separately, we restricted an exploratory analysis to configurations with exactly four counted attempts on every task. For each configuration and task we counted successes across the four attempts. Each verifier returned a binary reward. A timeout stopped further work, but the verifier could still accept files written before the deadline. We counted timeouts without a reward and recognised context-window overflows as failures. We excluded infrastructure errors and reran affected tasks where possible.

We capped costs for selected sweeps using token charges or elapsed accelerator time. The guard stopped Qwen3-4B-Instruct-2507, Qwen3-8B and Qwen3.5-4B on runtime and Ministral 3B, 8B and 14B and Llama 4 Scout on excessive token use. We excluded models stopped on their first sweep but retained completed trials from interrupted later sweeps. The supplement details the allowances, exceptions and route changes.

### 2.6 Statistical analysis

#### Release date and size

Let *s*_*i*_ of *n*_*i*_ counted attempts pass for configuration *i*. We gave each configuration equal weight in an ordinary least squares regression of its empirical log odds,

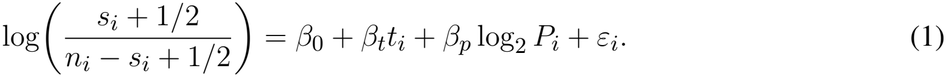

Here *t*_*i*_ is time in years since 1 July 2024 and *P*_*i*_ is total parameters in billions. The half-count correction keeps the outcome finite even for zero passes. The slopes measure change per year and per parameter doubling, respectively, holding the other predictor fixed. We compared the joint fit with each single-predictor fit on the same configurations and used heteroscedasticity-consistent (HC3) standard errors. Supplementary Methods describe the trial-level mixed model and sensitivity analyses.

#### Item response theory (IRT)

A pass rate gives equal credit for each success. To ask how success depends on the task, we treated configurations as test takers and tasks as items (Bock and Aitkin, 1981; Maia Polo et al., 2024). Let *Y*_*ij*_ count passes in *n*_*ij*_ attempts by configuration *i* on task *j*. Our two-parameter logistic model was

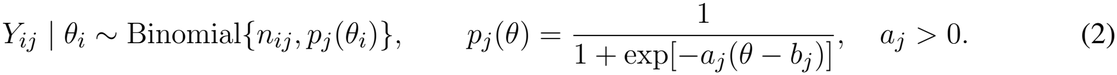

Each configuration has one latent ability *θ*_*i*_ summarising its performance across the panel. We fixed the scale by assuming *θ*_*i*_ ~ *N* (0, 1). Each task has two parameters. Its difficulty *b*_*j*_ is the ability at which the probability of passing is one half. Its discrimination *a*_*j*_ gives the increase in log odds per unit of ability. At the midpoint the slope of the probability curve is *a*_*j*_*/*4. Thus two equally difficult tasks can differ in how sharply they separate configurations near their common threshold.

We estimated task parameters by penalised marginal maximum likelihood, integrating over ability. We then used each configuration’s observed responses to estimate its posterior mean ability and central 95% interval, holding task parameters fixed. The model assumes independent attempts conditional on ability and task parameters.

#### Agent time

We divided the elapsed agent time of each attempt into waiting for the language model (the summed duration of its API requests), command time (from each reply to the next request, including waits requested by the agent) and a remainder, reconstructed in the same way for every attempt (Supplementary Material). All commands ran on one cluster, whereas waiting time also reflects the service behind each model. To compare speed regardless of which tasks were passed, we regressed the log time of passed attempts on configuration and task.

## 3 RESULTS

### 3.1 Smaller models made rapid progress from 2025 to 2026

Among models with up to 40 billion parameters, the median pass rate rose from 14.5% for 2025 releases to 81.3% for 2026 releases (Figure 1). Even the best-performing model in this size range in 2025 would have ranked below the median in 2026.

**Figure 1.**
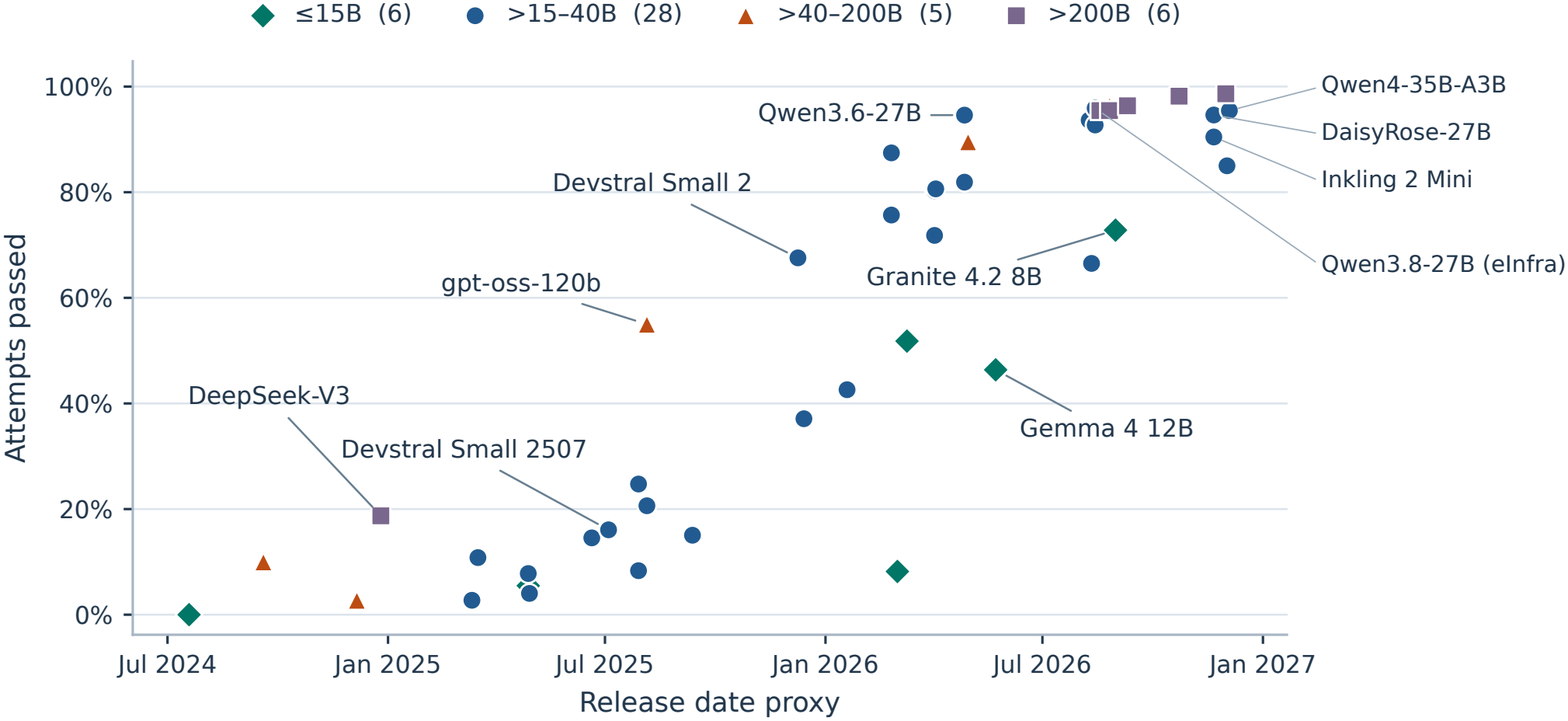
Pass rate by approximate release date. Each point represents one of the 45 hosted configurations. The colours and shapes indicate total parameters in billions. Labels at the right identify four selected configurations of at most 40B parameters released from August 2026. Other points at similar dates and rates can overlap. Table S1 gives every numerator and denominator.

The change was apparent within months. Devstral Small 2, released in December 2025, passed more than three times as often as its July predecessor despite being almost the same size. In 2026, Qwen3.8-27B passed 95.9% of attempts on e-INFRA CZ and 92.7% on OpenRouter (Supplementary Table S1).

### 3.2 Release date explained more variation than parameter count

Across the 45 hosted configurations, release date and log size were weakly correlated (Spearman *ρ* = 0.25). Date alone explained 82% of the between-configuration variation in empirical log odds. Size alone explained 21%. Together they explained 88%. At fixed size, a year later on the release calendar corresponded to an increase of 3.10 log-odds units (HC3 standard error 0.21). At fixed date, doubling size corresponded to an increase of 0.33 (0.07).

Removing the duplicate e-INFRA CZ deployments of Gemma 4 31B and Qwen3.8-27B gave 3.05 and 0.35, respectively. The same model can score differently on different services (Gemma 4 31B: 80.3% versus 71.8%), so each result describes a deployment rather than a model (Supplementary Table S2). The association with date also persisted within the group at or below 40B (3.30 per year). The trial-level analysis gave the same direction for both predictors. The association with size alone was weaker than that with date because the panel includes large early models with low scores alongside smaller recent models with high scores. Comparing configurations of similar date revealed a positive association with size.

### 3.3 The most difficult tasks required inference from reads or assemblies

Only 4/157 attempts recovered the requested genome properties from *k*-mer spectra, and 23/159 identified the structural differences between an assembly and a reference. These tasks had the highest fitted difficulties (*b* = 3.76 and 2.41, Supplementary Figure S1). Time limits were frequently reached on both tasks, in 77 and 69 attempts, respectively.

The three statistical-genetics tasks ranked third, sixth and eighth by fitted difficulty. The adjusted GWAS passed in 60/172 attempts (*b* = 1.26), polygenic scoring in 76/178 (*b* = 0.78) and reference projection in 79/175 (*b* = 0.68). Across these tasks, configurations dated before 2026 passed 8/189 attempts compared with 207/336 for those dated 2026. These pooled counts give more weight to configurations with more attempts. Even a high overall score could mask difficulty on these tasks. Granite 4.2 8B passed 158 of 208 attempts on the other tasks but none of its nine counted statistical-genetics attempts.

In an exploratory analysis, we examined where the eight hosted configurations with overall pass rates above 95% still failed. Across 1,760 counted attempts, they failed 62 times. Genome profiling accounted for 28 failures in 32 attempts and structural variant detection for 10 in 32. Together, these two tasks accounted for 38 of 62 failures (61%). By contrast, the same configurations passed 30 of 32 GWAS attempts. Each of these eight configurations contributed four attempts per task.

Figure 2 places the models on the same scale as the tasks. For example, the fitted GWAS curve (*a* = 2.20, *b* = 1.26) gives pass probabilities of 6% at ability zero, 50% at the task threshold and 84% at ability two. Hosted Inkling 2 Mini had an estimated ability of 1.55 (95% interval 1.24–1.88). Its estimated ability exceeded the GWAS threshold, yet it passed only two of four GWAS attempts. Figure 3 shows where individual outcomes depart from the broad gradient in performance. The order of rows and columns was estimated from these same data.

**Figure 2.**
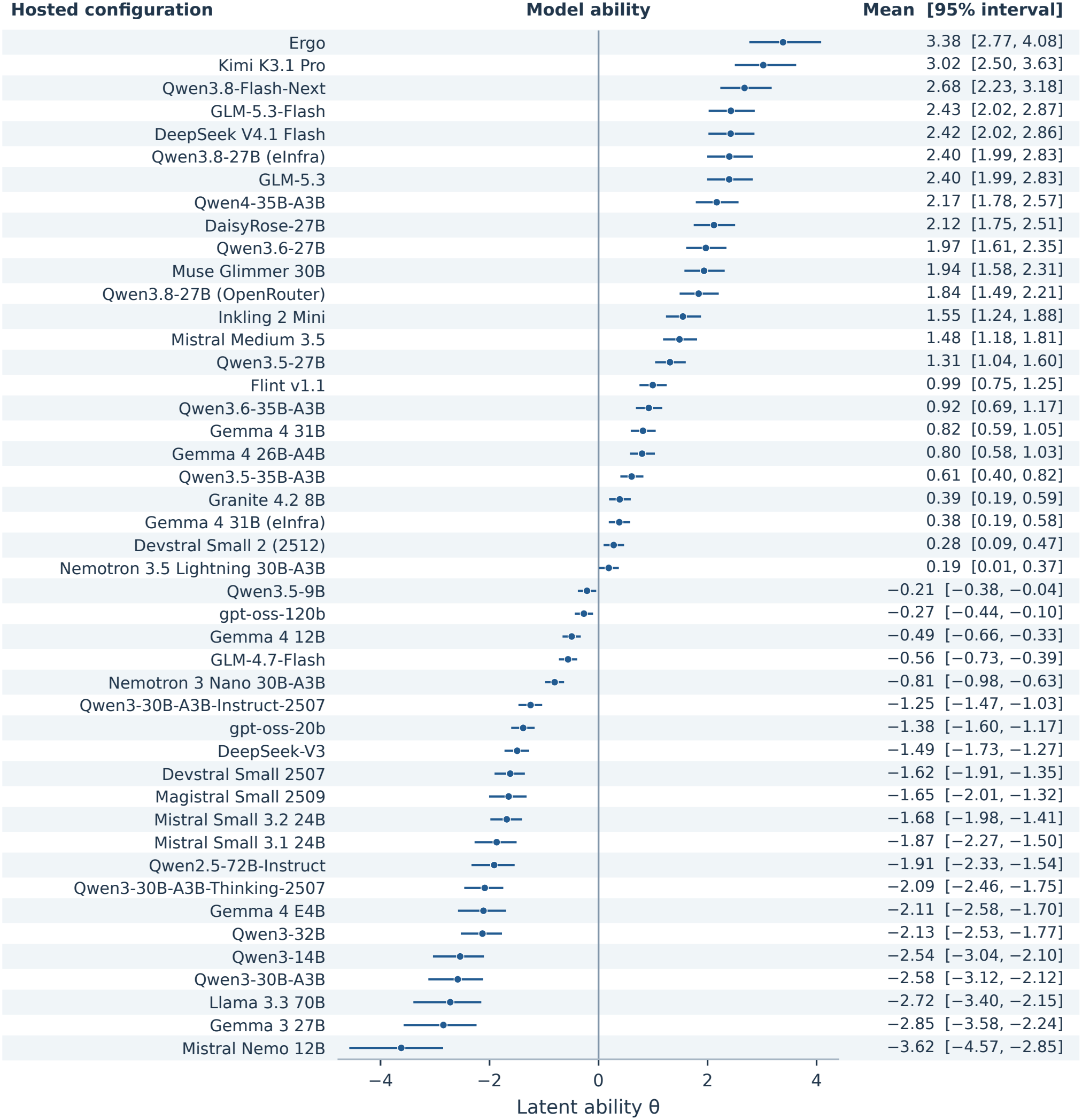
Estimated ability of the 45 hosted configurations. Points are posterior means on the item response scale. Lines show central 95% posterior intervals conditional on the fitted task parameters. Zero marks the centre of the reference distribution. Rows are ordered by the point estimates. Closely spaced estimates do not establish a reliable ordering.

**Figure 3.**
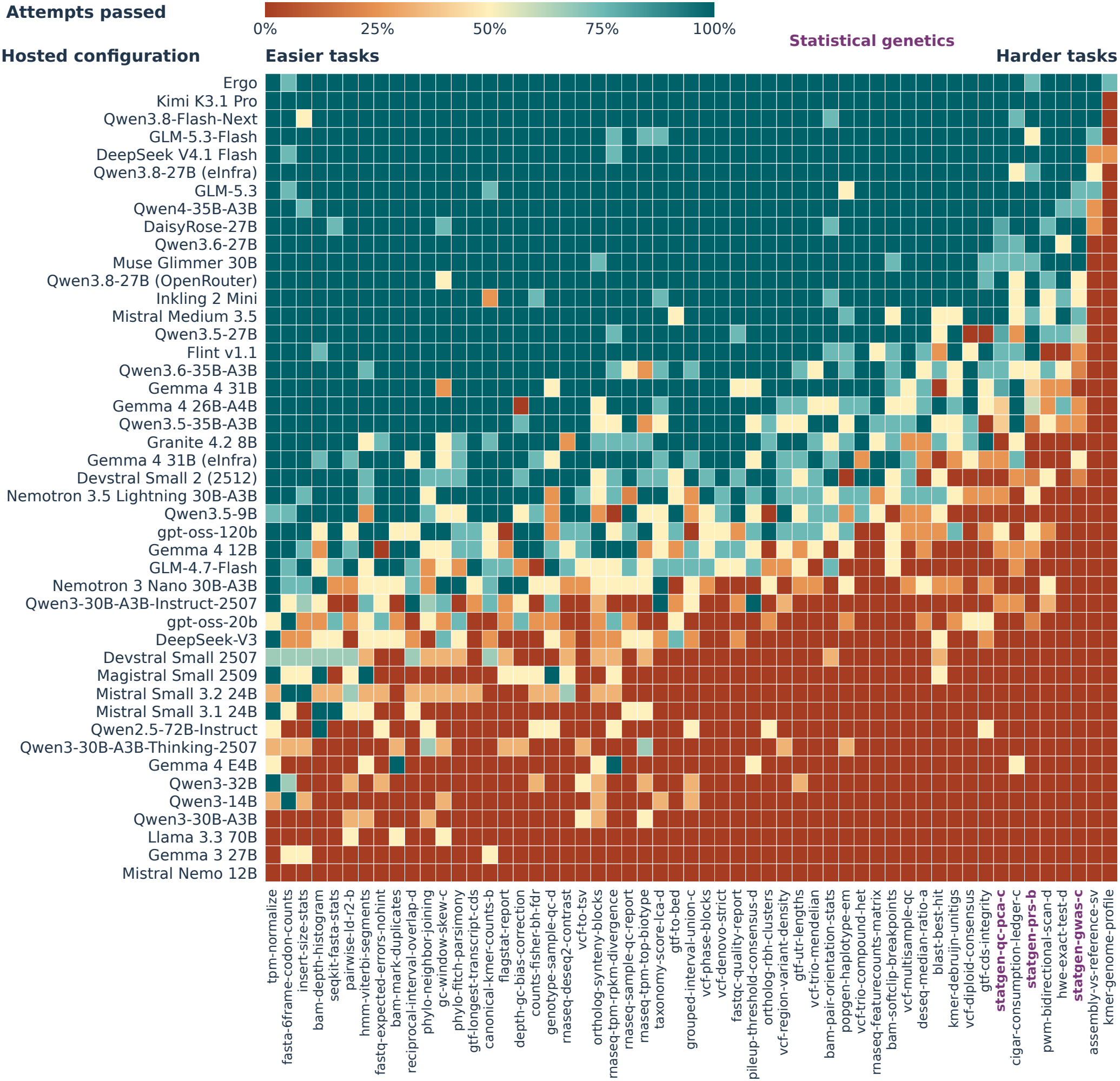
Observed success on each task. Rows follow Figure 2. Columns run from lower to higher fitted difficulty. Each cell gives the fraction of counted attempts that passed, with one to five attempts per cell. Every combination was observed. Purple labels identify the three statistical-genetics tasks. The fit determines the ordering only.

### 3.4 Which tasks could the same agent repeat reliably?

Sixteen hosted configurations had four counted attempts on every task. Across the resulting 880 configuration–task pairs, 831 passed at least once, 682 passed all four times and 149 had a mixture of successes and failures. The pass rate across individual attempts was 87.3% (3,072/3,520). This subset favours well-covered deployments and excludes most older models.

All 16 configurations passed every attempt on four tasks, including TPM normalisation. For GWAS, 14 configurations passed at least once, but only seven passed all four times. For genome profiling, 14 of the 16 never passed.

### 3.5 Most of the agent’s time was spent waiting for the language model

A passed attempt took a median of 1.3 minutes (interquartile range 0.7–2.6) and six requests to the language model. Across the 8,833 counted attempts, the agent spent 74% of its time waiting for the model’s replies and 24% running commands. Within passed attempts, the shares were 85% and 13%. Across all attempts, the share spent waiting for the model ranged from 31.1% to 96.5% by configuration. Figure 4 shows the breakdown for passed attempts.

**Figure 4.**
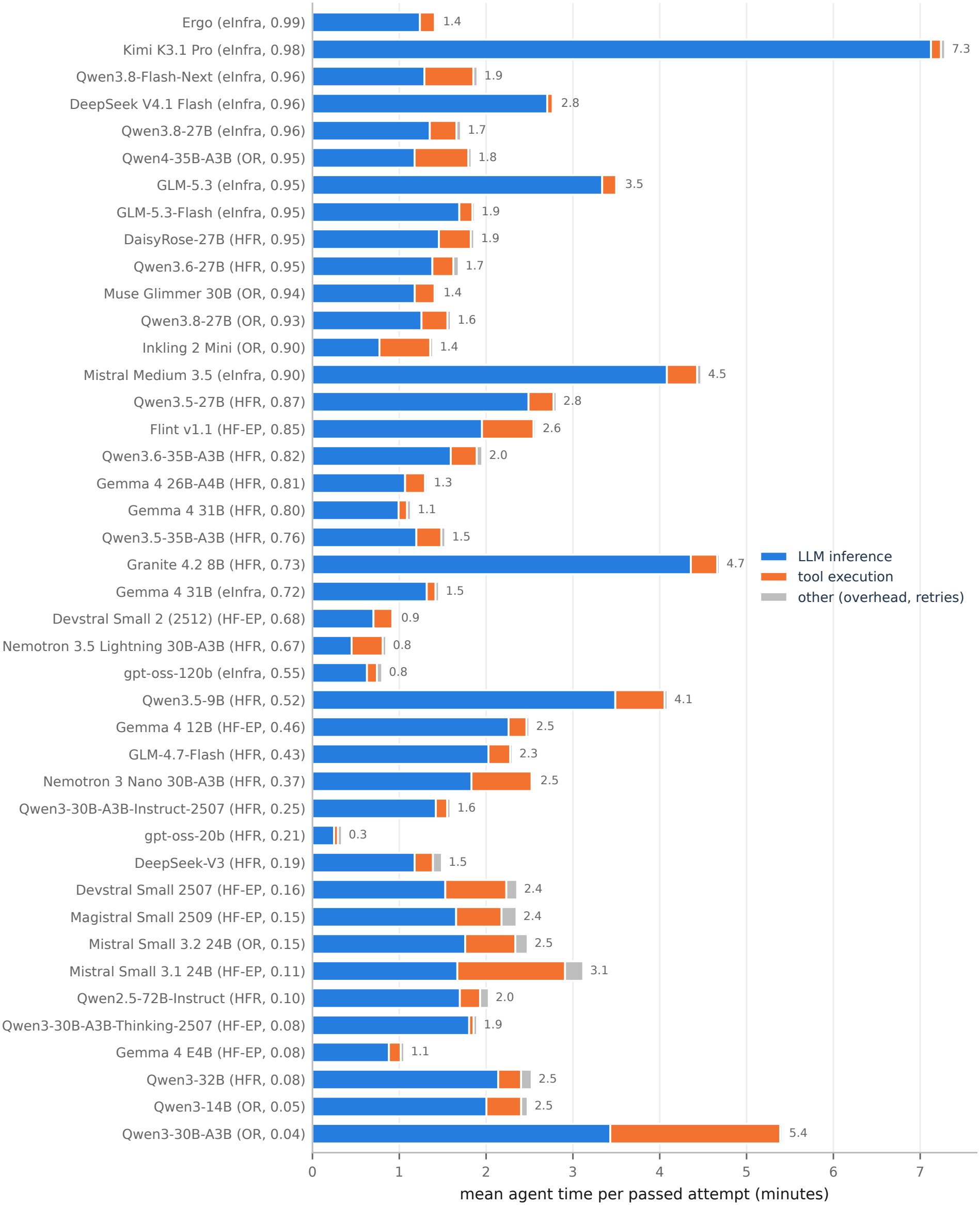
Where the agent spent its time on passed attempts. Bars give the mean minutes per passed attempt spent waiting for the language model, running commands in the task container (including waits requested by the agent) and on other agent activity. The 42 hosted configurations with at least five passed attempts are ordered by pass rate. Parentheses give the service and the pass rate (eInfra, e-INFRA CZ; OR, OpenRouter; HFR, Hugging Face Inference Providers; HF-EP, our Hugging Face Inference Endpoints). Each mean covers only the tasks that the configuration passed, so weaker configurations are averaged over easier tasks.

Waiting time includes service delays as well as model inference. The same model can therefore take different amounts of time on different services (Supplementary Figure S2).

Among the 42 configurations with at least five passes, higher pass rates were weakly associated with shorter task-adjusted times per successful attempt (Spearman *ρ* = −0.33).

### 3.6 Routine analyses on a laptop

Running entirely on the laptop, the agent with Inkling 2 Mini completed 48 of the 55 tasks. It correctly identified Mendelian violations in a trio, summarised alignment coverage, computed a batch-adjusted differential expression contrast and projected study samples onto reference principal components. Within the standard limits, most failures (11 of 13) reached the time limit, so this result reflects speed as well as ability; hosted, the same model passed 90.5% of attempts.

## 4 DISCUSSION

### 4.1 Which tasks are worth delegating?

Our results suggest three groups of tasks. In the first group, the strongest configurations succeed on every attempt, and a researcher can delegate the work with the routine checks they would apply to a colleague’s output. In the second group, strong configurations usually succeed but repeated attempts disagree. Such tasks can be delegated only if checking is planned in advance, for example by asking the agent to return the intermediate results on which its answer depends. A single successful run says little about the next one (Yao et al., 2025), and a researcher faced with two different answers has no answer key. Finally, the third group of tasks still defeats most configurations and warrants close expert supervision.

With a median of 1.3 minutes per successful hosted attempt, verification and correction may account for much of the time spent by the researcher. A crossover study in which bioinformaticians complete matched tasks with and without an agent could measure the time to a verified result and how often errors escape review.

### 4.2 Can an agent work inside a trusted research environment (TRE)?

Suppose a group has developed a polygenic score for a quantitative trait, and a suitable cohort is held in a TRE at another institution. The researchers want to know how much additional variation the score explains after adjustment for age, sex and population structure. This is precisely the question posed by our polygenic scoring task.

With the model running inside the TRE, prompts, execution logs and intermediate files stay there, and the agent has no network route for sending data out. In Five Safes terms, the agent becomes part of the safe setting, while the data access approval still defines safe people and safe projects (Desai et al., 2016). Local models have already been evaluated for preparing longitudinal cohort data (Nixon et al., 2026).

Isolation does not remove every risk. An agent that executes commands can also damage the data it works on, for example by deleting or overwriting files after a faulty step or after instructions injected through its inputs. The agent should therefore work on a copy of the data, with write access limited to its own workspace and the agent itself enclosed in the environment. BioTerm-Bench itself already runs on TRE infrastructure. Our e-INFRA CZ runs used the same servers, Kubernetes platform and model endpoints that are available inside the CERIT-SC SensitiveCloud TRE, only with non-sensitive data. The benchmark was not designed to test security, egress of personal data or output checking. Its purpose is to measure what open-weight models that can run inside a TRE are capable of, as a first step towards agentic analysis of sensitive data in TREs.

Running locally also comes at a cost in speed. Even on hosted services, the agent spent most of its time waiting for the model (Figure 4). On the laptop, Inkling 2 Mini generated about 16 tokens per second, and a typical attempt took 12 minutes, against under a minute through a hosted service. That is acceptable for a batch analysis but slow for interactive work such as AI-assisted coding. Proprietary frontier models are typically faster still, although we did not measure them.

### 4.3 Limitations and future directions

We evaluated a selected panel of related models with one agent. Release dates approximate availability, and parameter counts capture neither training effort nor serving conditions (Zhang et al., 2026). Budget exclusions and unequal replication further limit inference about the causes of progress. The benchmark is also approaching saturation: the eight configurations with pass rates above 95% passed every attempt on 41 of the 55 tasks. Tracking future models will require harder tasks.

We did not evaluate proprietary frontier models, which cannot run inside a TRE. Evaluating them on the same tasks would show how many months open-weight models trail behind, and so how soon an analysis that a proprietary model handles today could run locally.

Future tasks could also give the agent less guidance. Our GWAS task specifies when to transform the phenotype, although transforming before or after covariate adjustment can change power (McCaw et al., 2020). Paired tasks could first request a specified analysis and then a justified choice of method, linking execution to the scientific judgement tested by GeneBench-Pro (Li et al., 2026).

## DATA AVAILABILITY STATEMENT

The project repository is https://github.com/ML-Bioinfo-CEITEC/BioTerm-Bench. The raw agent traces of every run analysed in the main text, the model register and the trial-level and task-level outcome tables are archived at Zenodo (https://doi.org/10.5281/zenodo.25400072). Traces of the four models in Supplementary Table S5 are available from the authors on request.

## AUTHOR CONTRIBUTIONS

AM ran evaluation jobs on the CERIT-SC Kubernetes cluster. DK designed two tasks and proposed several elements of the study design. VB formulated the ideas on trusted research environments. PŠ designed the original 50 tasks, ran evaluation jobs on Kubernetes, OpenRouter and Hugging Face, and wrote the original draft. All authors reviewed the manuscript, contributed to its revision and approved the submitted version.

## ACKNOWLEDGMENTS

We thank Hugging Face for USD 401 in free credits, which we used for model inference. OpenAI Codex (GPT-6, OpenAI, https://openai.com/codex/) and Claude Code (Claude Opus 5.5, Anthropic, https://claude.com/claude-code) were used for AI-assisted coding, literature searches, numerical checks, figure preparation and text editing. The authors reviewed all outputs and take full responsibility for the content of this article.

## SUPPLEMENTARY MATERIAL

The supplement describes task design, grading, exclusions and sensitivity analyses. Figure S1 shows task difficulty and discrimination and Figure S2 compares the speed of the strongest configurations. Tables S1–S4 report model characteristics, execution details, regression estimates and individual task outcomes.

