## Supplementary material for "BioTerm-Bench: A Harbor-Compatible Benchmark for Tracking Open-Model Progress on Terminal Bioinformatics Tasks": Suppl. materials

#### 1 SUPPLEMENTARY METHODS

##### 1.1 Reference-panel projection (`statgen-qc-pca-c`)

Reference variants carry rs identifiers and study variants use chromosome and position. Match on locus and allele pair, recode the study dosage if the alleles are reversed, and remove variants with reference minor allele frequency below 0.05. Using the reference alternate allele frequency $p$, standardise the dosage $g$ in both panels as $(g - 2p)/\sqrt{2p(1-p)}$, with missing entries set to zero after standardisation. Obtain two right singular vectors from the reference matrix. Project study samples onto these axes and classify by Euclidean distance to the nearest labelled reference centroid.

The verifier matches sample identifiers and requires an absolute Pearson correlation of at least 0.999 for each component and at least 98% label agreement. Components can change sign. Matching solely on position without reversing study dosages fails this test. The population labels are simulated classes.

##### 1.2 Covariate-adjusted association (`statgen-gwas-c`)

Intersect VCF sample identifiers with phenotype and covariate files, excluding missing traits (including $-9$) and incomplete covariates. Apply the inverse standard normal distribution function to $(r - 3/8)/(n + 1/4)$, where $r$ is the average rank for ties among the $n$ eligible samples. Fit ordinary least squares at each variant with an intercept, alternate allele dosage, age, sex, two batch indicators and four principal components. Omit missing genotypes separately at each locus. Use a two-sided $t$ test and reverse the effect sign when the alternate allele is the major allele in that sample.

Return the association table and a separate lead-variant record. The grader checks the lead record and 29 of the 1,500 table rows: the three causal variants, the variant confounded by population structure and 25 rows drawn once with a fixed seed when the task was generated. Every attempt is checked on the same rows. It checks allele identity, analysed sample size, effect, standard error, significance and, in the table, effect allele frequency. The relative tolerance for effects and standard errors is $10^{-4}$ with an absolute floor of $10^{-7}$. On the $-\log_{10} p$ scale the tolerance is the larger of 0.01 and 0.001 times the reference value on that scale. Skipping the transformation or reporting all effects for the alternate allele fails. An error affecting a fifth of the rows would escape all 25 random rows with probability $0.8^{25} \approx 0.4\%$. Unchecked rows could still contain errors.

##### 1.3 Polygenic scoring (`statgen-prs-b`)

Match weights indexed by genomic position to target genotypes indexed by rs identifier. Exclude strand-ambiguous A/T and C/G pairs. Allow direct, swapped and strand-complemented matches and drop incompatible alleles. Sum the effect allele counts multiplied by their weights. Replace a missing count by the mean count for that variant in the target sample.

Return the exact set of weight identifiers used, the score for each target individual, sample and variant counts, and the ordinary $R^2$ of two nested regressions. The baseline uses age, sex and four principal components. The second model adds the score. The grader checks both $R^2$ values and their difference, with relative tolerances of $10^{-5}$ and $10^{-4}$ respectively and an absolute floor of $10^{-6}$. Retaining palindromic sites or ignoring strand complements changes the variant set and fails verification.

### 2 EXECUTION AND EXCLUSIONS

#### 2.1 Task environment and agent

The hosted runs used Kubernetes task containers on CERIT-SC. The image was `bioterm-base:v1` except for four tasks using `bioterm-rnaseq:v1`. The accelerators in Table S2 served the model, separately from the task environment. We reconstructed the timing of each attempt from API request durations and timestamps in the agent's log. Command time is the interval from one step's time stamp to the next minus the next request, and for the last step the interval to the end of execution. Rounding and overlap in the reconstructed intervals meant that summed components exceeded total elapsed time by 0.17% across the panel. On 345 attempts with separately recorded timings, the reconstruction reproduced the recorded model and total times exactly and gave 11% more command time, because it also counts the agent's own processing between steps.

#### 2.2 Budget and route decisions

For token-priced sweeps subject to the budget guard, the 55-task allocation was US$5.29, with a minimum allowance of US$0.50 for a refill. Dedicated endpoints used a runtime cap based on the hourly accelerator charge. The allowance covered a sweep of tasks. Extra sweeps and refill jobs could raise the total. The Mistral Small 3.1 jobs cost approximately US$45 combined. Flint's dedicated jobs were allocated US$10 per full sweep.

The guard stopped Qwen3-4B-Instruct-2507, Qwen3-8B and Qwen3.5-4B on elapsed time. The three Ministral sizes and Llama 4 Scout incurred high token use. Of these, Ministral 3B and Llama 4 Scout accumulated approximately 73 million and 58 million input tokens respectively. All seven partial runs are excluded. We excluded Nemotron 3 Nano 4B because 43 of 55 trials had parsing errors. The server lacked a reasoning parser, so reasoning text entered the command stream. Rate limits affected 109 of 208 records on the free Flint route and 24 of 52 on the initial Qwen3-32B route. We used the dedicated Flint deployment and the Hugging Face router for Qwen3-32B, excluding the earlier records in full.

#### 2.3 Coverage and incomplete experiments

The 45 hosted configurations covered all 2,475 possible configuration–task pairs. We counted 8,833 attempts. The verifier graded 8,798, including 764 timeouts of which 38 passed. One further timeout produced no reward and 34 attempts exceeded the context limit. We excluded 351 records classified as infrastructure failures.

The comparison of models with up to 40 billion parameters included 13 configurations dated 2025 and 20 dated 2026. The two deployments each of Gemma 4 31B and Qwen3.8-27B contributed separate observations. DaisyRose-27B is a fine-tuned version of Qwen3.8-27B.

An unavailable endpoint invalidated the first run of the three new tasks for Mistral Medium 3.5, and we repeated them after the service returned. Provider errors for DeepSeek-V3 reported a combined token limit, and we counted them as context-window failures.

We ran the task containers locally in Docker on a MacBook Air with an Apple M4 chip and 32 GB of unified memory. Ollama served the models locally, one trial at a time. We used the Unsloth `UD-Q4_K_M` GGUF file of Inkling 2 Mini with a 32,768-token context and default sampling settings. Its Hugging Face model card gives 26.4B total and 3.4B active parameters. Tables S1 and S4 use the original task deadlines. The 60-minute reruns of all 13 failed tasks, reported in the main text, did not contribute to these estimates.

### 3 MODEL REGISTER

**Table S1. Model characteristics and observed outcomes.** H denotes included hosted configurations, L local experiments, B budget stops, R replaced routes and S a serving problem. Only H rows enter the panel statistics. Partial results in the other groups are provided to document selection. IDs link the two tables.

| ID | Model | Month | Source | Total/active (B) | Tasks | $k$ | Passes/$n$ | % |
|---|---|---|---|---|---|---|---|---|
| H01 | Mistral Nemo 12B | 2024-07 | L | 12/12 | 55 | 3–4 | 0/167 | 0.0 |
| H02 | Qwen2.5-72B-Instruct | 2024-09 | H | 72.7/72.7 | 55 | 2 | 11/110 | 10.0 |
| H03 | Llama 3.3 70B | 2024-12 | H | 70.6/70.6 | 55 | 2 | 3/110 | 2.7 |
| H04 | DeepSeek-V3 | 2024-12 | H | 671/37 | 55 | 3–4 | 41/219 | 18.7 |
| H05 | Gemma 3 27B | 2025-03 | L | 27/27 | 55 | 2 | 3/110 | 2.7 |
| H06 | Mistral Small 3.1 24B | 2025-03 | L | 24/24 | 55 | 1–3 | 12/111 | 10.8 |
| H07 | Qwen3-14B | 2025-04 | L | 14.8/14.8 | 55 | 2–4 | 9/164 | 5.5 |
| H08 | Qwen3-32B | 2025-04 | L | 32.8/32.8 | 55 | 2–3 | 12/154 | 7.8 |
| H09 | Qwen3-30B-A3B | 2025-04 | L | 30.5/3.3 | 55 | 2–3 | 6/149 | 4.0 |
| H10 | Mistral Small 3.2 24B | 2025-06 | L | 24/24 | 55 | 2–4 | 24/165 | 14.5 |
| H11 | Devstral Small 2507 | 2025-07 | H | 23.6/23.6 | 55 | 3–4 | 27/168 | 16.1 |
| H12 | Qwen3-30B-A3B-Instruct-2507 | 2025-07 | L | 30.5/3.3 | 55 | 3–4 | 47/190 | 24.7 |
| H13 | Qwen3-30B-A3B-Thinking-2507 | 2025-07 | H | 30.5/3.3 | 55 | 3–4 | 14/168 | 8.3 |
| H14 | gpt-oss-20b | 2025-08 | L | 21/3.6 | 55 | 4–5 | 46/223 | 20.6 |
| H15 | gpt-oss-120b | 2025-08 | L | 117/5.1 | 55 | 4 | 121/220 | 55.0 |
| H16 | Magistral Small 2509 | 2025-09 | H | 24/24 | 55 | 2–3 | 17/113 | 15.0 |
| H17 | Devstral Small 2 (2512) | 2025-12 | H | 24/24 | 55 | 3–5 | 150/222 | 67.6 |
| H18 | Nemotron 3 Nano 30B-A3B | 2025-12 | L | 31.6/3.2 | 55 | 2–5 | 82/221 | 37.1 |
| H19 | GLM-4.7-Flash | 2026-01 | L | 31/3 | 55 | 4–5 | 95/223 | 42.6 |
| H20 | Qwen3.5-27B | 2026-02 | L | 27/27 | 55 | 4–5 | 195/223 | 87.4 |
| H21 | Qwen3.5-35B-A3B | 2026-02 | L | 35/3 | 55 | 4–5 | 168/222 | 75.7 |
| H22 | Gemma 4 E4B | 2026-03 | H | 8/4 | 55 | 2 | 9/110 | 8.2 |
| H23 | Qwen3.5-9B | 2026-03 | L | 9.7/9.7 | 55 | 4–5 | 115/222 | 51.8 |
| H24 | Gemma 4 31B | 2026-04 | L | 31/31 | 55 | 4–5 | 179/223 | 80.3 |
| H25 | Gemma 4 31B (eInfra) | 2026-04 | L | 31/31 | 55 | 4 | 158/220 | 71.8 |
| H26 | Gemma 4 26B-A4B | 2026-04 | L | 26/4 | 55 | 4–5 | 179/222 | 80.6 |
| H27 | Qwen3.6-27B | 2026-04 | L | 27/27 | 55 | 4–5 | 210/222 | 94.6 |
| H28 | Qwen3.6-35B-A3B | 2026-04 | L | 35/3 | 55 | 4–5 | 181/221 | 81.9 |
| H29 | Mistral Medium 3.5 | 2026-04 | L | 128/128 | 55 | 4 | 197/220 | 89.5 |
| H30 | Gemma 4 12B | 2026-05 | H | 12/12 | 55 | 4 | 102/220 | 46.4 |
| H31 | Muse Glimmer 30B | 2026-08 | L | 30/30 | 55 | 4 | 206/220 | 93.6 |
| H32 | Nemotron 3.5 Lightning 30B-A3B | 2026-08 | L | 30/3 | 55 | 4–5 | 147/221 | 66.5 |
| H33 | Qwen3.8-27B (OpenRouter) | 2026-08 | L | 27/27 | 55 | 4 | 204/220 | 92.7 |
| H34 | Qwen3.8-27B (eInfra) | 2026-08 | L | 27/27 | 55 | 4 | 211/220 | 95.9 |
| H35 | GLM-5.3 | 2026-08 | L | 753/– | 55 | 4 | 210/220 | 95.5 |
| H36 | GLM-5.3-Flash | 2026-08 | L | 321/18 | 55 | 4 | 210/220 | 95.5 |
| H37 | Qwen3.8-Flash-Next | 2026-08 | P | 180/6 | 55 | 4 | 212/220 | 96.4 |
| H38 | Granite 4.2 8B | 2026-08 | L | 8.8/8.8 | 55 | 2–4 | 158/217 | 72.8 |
| H39 | DeepSeek V4.1 Flash | 2026-09 | L | 763/– | 55 | 4 | 212/220 | 96.4 |
| H40 | Kimi K3.1 Pro | 2026-10 | L | 2780/104 | 55 | 4 | 216/220 | 98.2 |
| H41 | Inkling 2 Mini | 2026-11 | L | 26.4/3.4 | 55 | 4 | 199/220 | 90.5 |
| H42 | DaisyRose-27B | 2026-11 | L | 27/27 | 55 | 4–5 | 211/223 | 94.6 |
| H43 | Ergo | 2026-12 | L | 1106/55 | 55 | 4 | 217/220 | 98.6 |
| H44 | Flint v1.1 | 2026-12 | L | 39.8/2.5 | 55 | 4 | 187/220 | 85.0 |

**Table S1.** Model characteristics and observed outcomes (continued)

| ID | Model | Month | Source | Total/active (B) | Tasks | $k$ | Passes/$n$ | % |
|---|---|---|---|---|---|---|---|---|
| H45 | Qwen4-35B-A3B | 2026-12 | L | 35/3 | 55 | 4 | 210/220 | 95.5 |
| L01 | Inkling 2 Mini (laptop 4-bit) | 2026-11 | L | 26.4/3.4 | 55 | 1 | 42/55 | 76.4 |
| B01 | Llama 4 Scout 17B-16E | 2025-04 | H | 109/17 | 47 | 1 | 0/47 | 0.0 |
| B02 | Qwen3-8B | 2025-04 | H | 8.2/8.2 | 43 | 1 | 2/43 | 4.7 |
| B03 | Qwen3-4B-Instruct-2507 | 2025-08 | H | 4/4 | 49 | 1 | 1/49 | 2.0 |
| B04 | Ministral 3B (2512) | 2025-12 | L | 3/3 | 9 | 1 | 0/9 | 0.0 |
| B05 | Ministral 8B (2512) | 2025-12 | L | 8.9/8.9 | 30 | 1 | 5/30 | 16.7 |
| B06 | Ministral 14B (2512) | 2025-12 | L | 13.9/13.9 | 17 | 1 | 2/17 | 11.8 |
| B07 | Qwen3.5-4B | 2026-02 | H | 4.7/4.7 | 52 | 1 | 21/52 | 40.4 |
| R01 | Qwen3-32B (OpenRouter) | 2025-04 | L | 32.8/32.8 | 23 | 1 | 2/23 | 8.7 |
| R02 | Flint v1.1 (OpenRouter free) | 2026-12 | L | 39.8/2.5 | 50 | 1–3 | 82/98 | 83.7 |
| S01 | Nemotron 3 Nano 4B | 2026-03 | H | 4/4 | 55 | 1 | 5/55 | 9.1 |

Month is a release proxy. L in the source column means first OpenRouter listing, H means Hugging Face repository creation, and P uses the listing for Qwen3.8-Flash as a proxy for Flash-Next. Dashes denote missing or inapplicable values. Counts in billions are registry estimates. The range $k$ covers counted attempts across observed tasks, $n$ is their sum, and percentages weight each attempt equally.

**Table S2. Deployment record by configuration.** Identifiers are request or checkpoint names, omitting client routing prefixes. HF denotes Hugging Face. Output and context limits are in tokens. Unknown GPU means the service did not identify its accelerator in the available records. Precision, engine, sampling settings and checkpoint revisions are unverified unless specified.

| ID | Identifier | Route and hardware | Settings |
|---|---|---|---|
| H01 | mistralai/mistral-nemo | OpenRouter<br>GPU unknown | 32,768 output |
| H02 | Qwen/Qwen2.5-72B-Instruct | HF router, DeepInfra<br>GPU unknown | 32k context, 8,192 output |
| H03 | meta-llama/Llama-3.3-70B-Instruct | HF router, DeepInfra<br>GPU unknown | 32,768 output |
| H04 | deepseek-ai/DeepSeek-V3 | HF router, DeepInfra<br>GPU unknown | 32,768 output |
| H05 | google/gemma-3-27b-it | HF router, DeepInfra<br>GPU unknown | 32,768 output |
| H06 | mistralai/Mistral-Small-3.1-24B-Instruct-2503 | HF endpoint<br>1 NVIDIA H200 | vLLM 0.29.0, Mistral format, 32,768 output |
| H07 | qwen/qwen3-14b | OpenRouter<br>GPU unknown | 32,768 output |
| H08 | Qwen/Qwen3-32B | HF router, DeepInfra<br>GPU unknown | 40,960 context, 16,384 output |
| H09 | qwen/qwen3-30b-a3b | OpenRouter<br>GPU unknown | 32,768 output |
| H10 | mistralai/mistral-small-3.2-24b-instruct | OpenRouter<br>GPU unknown | 32,768 output |
| H11 | mistralai/Devstral-Small-2507 | HF endpoint<br>1 NVIDIA A100 | vLLM 0.29.0, Mistral format, 32,768 output |

**Table S2.** Deployment record by configuration (continued)

| ID | Identifier | Route and hardware | Settings |
| --- | --- | --- | --- |
| H12 | Qwen/Qwen3-30B-A3B-Instruct-2507 | HF router, Nebius<br>GPU unknown | 32,768 output |
| H13 | Qwen/Qwen3-30B-A3B-Thinking-2507-FP8 | HF endpoint<br>1 NVIDIA A100 | vLLM 0.29.0, deepseek_r1 parser, 32,768 output |
| H14 | openai/gpt-oss-20b | HF router, CoreWeave<br>GPU unknown | 32,768 output |
| H15 | gpt-oss-120b | e-INFRA CZ<br>GPU unknown | No explicit output cap |
| H16 | mistralai/Magistral-Small-2509 | HF endpoint<br>1 NVIDIA A100 | vLLM 0.29.0, Mistral format and parser, 32,768 output |
| H17 | mistralai/Devstral-Small-2-24B-Instruct-2512 | HF endpoint<br>1 NVIDIA H200 | vLLM 0.29.0, FP8 checkpoint, 32,768 output |
| H18 | nvidia/NVIDIA-Nemotron-3-Nano-30B-A3B-BF16 | HF router, Nebius<br>GPU unknown | 32,768 output |
| H19 | zai-org/GLM-4.7-Flash | HF router, Cloudflare<br>GPU unknown | 32,768 output |
| H20 | Qwen/Qwen3.5-27B | HF router, DeepInfra<br>GPU unknown | 32,768 output |
| H21 | Qwen/Qwen3.5-35B-A3B | HF router, DeepInfra<br>GPU unknown | 32,768 output |
| H22 | google/gemma-4-E4B-it | HF endpoint<br>1 NVIDIA A100 | vLLM 0.29.0, 32,768 output |
| H23 | Qwen/Qwen3.5-9B | HF router, DeepInfra<br>GPU unknown | 32,768 output |
| H24 | google/gemma-4-31B-it | HF router, DeepInfra<br>GPU unknown | 32,768 output |
| H25 | gemma4 | e-INFRA CZ<br>GPU unknown | Gemma 4 31B, no explicit output cap |
| H26 | google/gemma-4-26B-A4B-it | HF router, DeepInfra<br>GPU unknown | 32,768 output |
| H27 | Qwen/Qwen3.6-27B | HF router, DeepInfra<br>GPU unknown | 32,768 output |
| H28 | Qwen/Qwen3.6-35B-A3B | HF router, DeepInfra<br>GPU unknown | 32,768 output |
| H29 | mistral-medium-3.5 | e-INFRA CZ<br>GPU unknown | No explicit output cap |
| H30 | google/gemma-4-12B-it | HF endpoint<br>1 NVIDIA A100 | vLLM 0.29.0, 32,768 output |
| H31 | meta/muse-glimmer-30b | OpenRouter<br>GPU unknown | No explicit output cap |
| H32 | nvidia/NVIDIA-Nemotron-3.5-Lightning-30B-A3B-BF16 | HF router, DeepInfra then CoreWeave<br>GPU unknown | 32,768 output |
| H33 | qwen/qwen3.8-27b | OpenRouter<br>GPU unknown | No explicit output cap |
| H34 | qwen3.8-27b | e-INFRA CZ<br>GPU unknown | No explicit output cap |
| H35 | glm-5.3 | e-INFRA CZ<br>GPU unknown | No explicit output cap |
| H36 | glm-5.3-flash | e-INFRA CZ<br>GPU unknown | No explicit output cap |
| H37 | qwen3.8-flash-next | e-INFRA CZ<br>GPU unknown | No explicit output cap |

**Table S2.** Deployment record by configuration (continued)

| ID | Identifier | Route and hardware | Settings |
| --- | --- | --- | --- |
| H38 | ibm-granite/granite-4.2-8b | HF router, CoreWeave<br>GPU unknown | 32,768 output |
| H39 | deepseek-v4.1-flash | e-INFRA CZ<br>GPU unknown | No explicit output cap |
| H40 | kimi-k3.1-pro | e-INFRA CZ<br>GPU unknown | No explicit output cap |
| H41 | thinkingmachines/inkling-2-mini | OpenRouter<br>GPU unknown | No explicit output cap |
| H42 | RadixArk/DaisyRose-27B | HF router, DeepInfra<br>GPU unknown | 32,768 output |
| H43 | ergo | e-INFRA CZ<br>GPU unknown | No explicit output cap |
| H44 | RecursiveSI/flint-v1.1 | HF endpoint<br>1 NVIDIA H200 | SGLang 0.5.16, alias flint, 32,768 output |
| H45 | qwen/qwen4-35b-a3b | OpenRouter<br>GPU unknown | No explicit output cap |
| L01 | bt-inkling-2-mini | Local Ollama<br>Apple M4, 32 GB | Unsloth UD-Q4_K_M GGUF, 32,768 context, 32,768 output |
| B01 | meta-llama/Llama-4-Scout-17B-16E-Instruct | HF router, DeepInfra<br>GPU unknown | 32,768 output |
| B02 | Qwen/Qwen3-8B | HF endpoint<br>1 NVIDIA A100 | vLLM 0.29.0, qwen3 parser, YaRN x4, 32,768 output |
| B03 | Qwen/Qwen3-4B-Instruct-2507 | HF endpoint<br>1 NVIDIA A100 | vLLM 0.29.0, 32,768 output |
| B04 | mistralai/ministral-3b-2512 | OpenRouter<br>GPU unknown | 32,768 output |
| B05 | mistralai/ministral-8b-2512 | OpenRouter<br>GPU unknown | 32,768 output |
| B06 | mistralai/ministral-14b-2512 | OpenRouter<br>GPU unknown | 32,768 output |
| B07 | Qwen/Qwen3.5-4B | HF endpoint<br>1 NVIDIA A100 | vLLM 0.29.0, qwen3 parser, 32,768 output |
| R01 | qwen/qwen3-32b | OpenRouter<br>GPU unknown | 32,768 output |
| R02 | recursive/flint-v1.1:free | OpenRouter<br>GPU unknown | No explicit output cap |
| S01 | nvidia/NVIDIA-Nemotron-3-Nano-4B-BF16 | HF endpoint<br>1 NVIDIA A100 | vLLM 0.29.0, remote code enabled, 32,768 output |

### 4 STATISTICAL DETAILS

#### 4.1 Sensitivity to sampling and model identity

**Table S3. Associations with empirical log odds of passing.** Each row fits both predictors simultaneously. Entries are slopes with HC3 standard errors in parentheses. The date unit is one year and the size unit is one doubling of total parameters. $N$ counts configurations.

| Specification | $N$ | Date | Size | $R^2$ |
| --- | ---: | ---: | ---: | ---: |
| Primary analysis | 45 | 3.098 (0.210) | 0.334 (0.069) | 0.883 |
| Equal weight per observed task | 45 | 3.094 (0.209) | 0.333 (0.069) | 0.883 |
| Omit two potentially redundant deployments | 43 | 3.049 (0.207) | 0.345 (0.068) | 0.887 |
| At most 40B | 34 | 3.302 (0.231) | 0.785 (0.328) | 0.868 |

#### 4.2 Trial-level and task-level models

For the 8,833 attempts from the 45 hosted configurations, let $Z_{ijr}$ indicate a pass on attempt $r$ of task $j$ by configuration $i$. With $x_i = \log_2 P_i$, we used

$$
\begin{aligned}
Z_{ijr} \mid u_i, v_j &\sim \mathrm{Bernoulli}(\pi_{ij}), \\
\mathrm{logit}(\pi_{ij}) &= \alpha + \gamma_t(t_i - \bar{t}) + \gamma_p(x_i - \bar{x}) + u_i + v_j, \\
u_i &\sim N(0, \sigma_u^2), \qquad v_j \sim N(0, \sigma_v^2).
\end{aligned}
\tag{S1}
$$

The bars denote trial-weighted means. The independent random intercepts account for differences among configurations and among tasks. Variational Bayes estimation in `statsmodels` gave posterior means of 4.26 per year and 0.60 per doubling (approximate posterior standard deviations 0.07 and 0.02). These conditional slopes differ in interpretation from the regression of configuration-level log odds. The approximation can understate uncertainty.

#### 4.3 Estimating task parameters and scoring configurations

The IRT fit uses all 45 hosted configurations. For observed tasks $J_i = \{j : n_{ij} > 0\}$, let $y_{ij}$ denote the observed number of passes. With $p_j$ defined in the main text, the conditional likelihood of the response pattern is

$$L_i(t) = \prod_{j \in J_i} \binom{n_{ij}}{y_{ij}} p_j(t)^{y_{ij}} \{1 - p_j(t)\}^{n_{ij} - y_{ij}}. \tag{S2}$$

Here $t$ is a possible ability value. Write $\phi$ for the standard normal density and $\lambda_j = \log a_j$. We used L-BFGS-B to maximise

$$\sum_i \log \int_{-\infty}^{\infty} L_i(t)\phi(t)\,dt - \frac{1}{2} \sum_j \left[ \left( \frac{\lambda_j}{0.5} \right)^2 + \left( \frac{b_j}{2.5} \right)^2 \right]. \tag{S3}$$

The penalties shrink extreme slopes towards one and difficulties towards zero. With the fitted task parameters held fixed, the posterior density and expected a posteriori estimate are

$$f_i(t \mid \mathbf{y}_i) = \frac{L_i(t)\phi(t)}{\int L_i(z)\phi(z)\,dz}, \qquad \widehat{\theta}_i = \int t f_i(t \mid \mathbf{y}_i)\,dt. \tag{S4}$$

Figure 2 reports the 2.5th and 97.5th percentiles of this density. These intervals omit uncertainty in the task parameters. We evaluated integrals on a grid from $-9$ to $9$ in steps of 0.025. Halving the step changed every posterior mean by less than 0.001 and each interval endpoint by less than 0.003. A single dimension can conceal specialisation in particular task families.

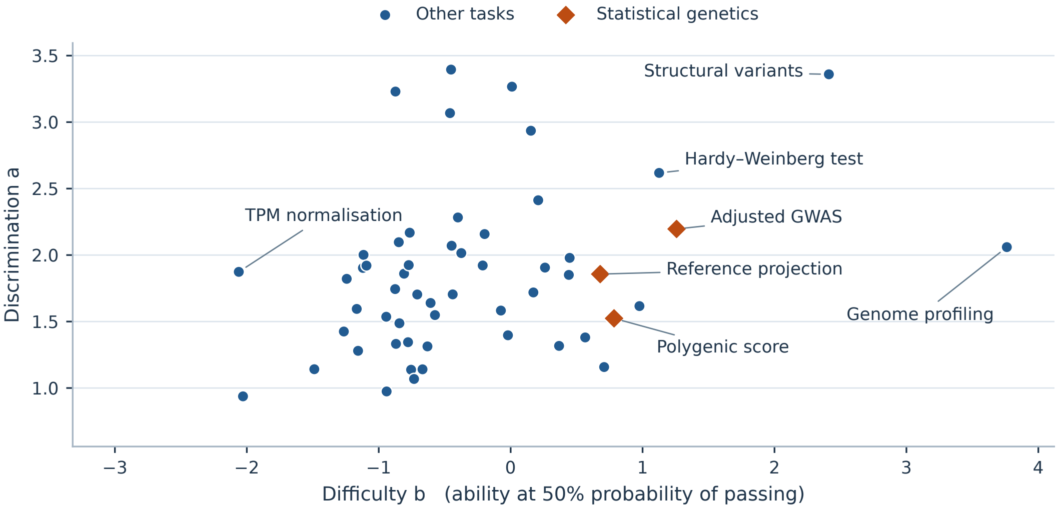


**Figure S1. Difficulty and discrimination of the 55 tasks.** Higher points indicate steeper probability curves around the threshold. The diamonds mark GWAS, polygenic scoring and reference projection, with fitted discriminations of 2.20, 1.52 and 1.86, respectively. TPM, transcripts per million.

#### 4.4 Agent time

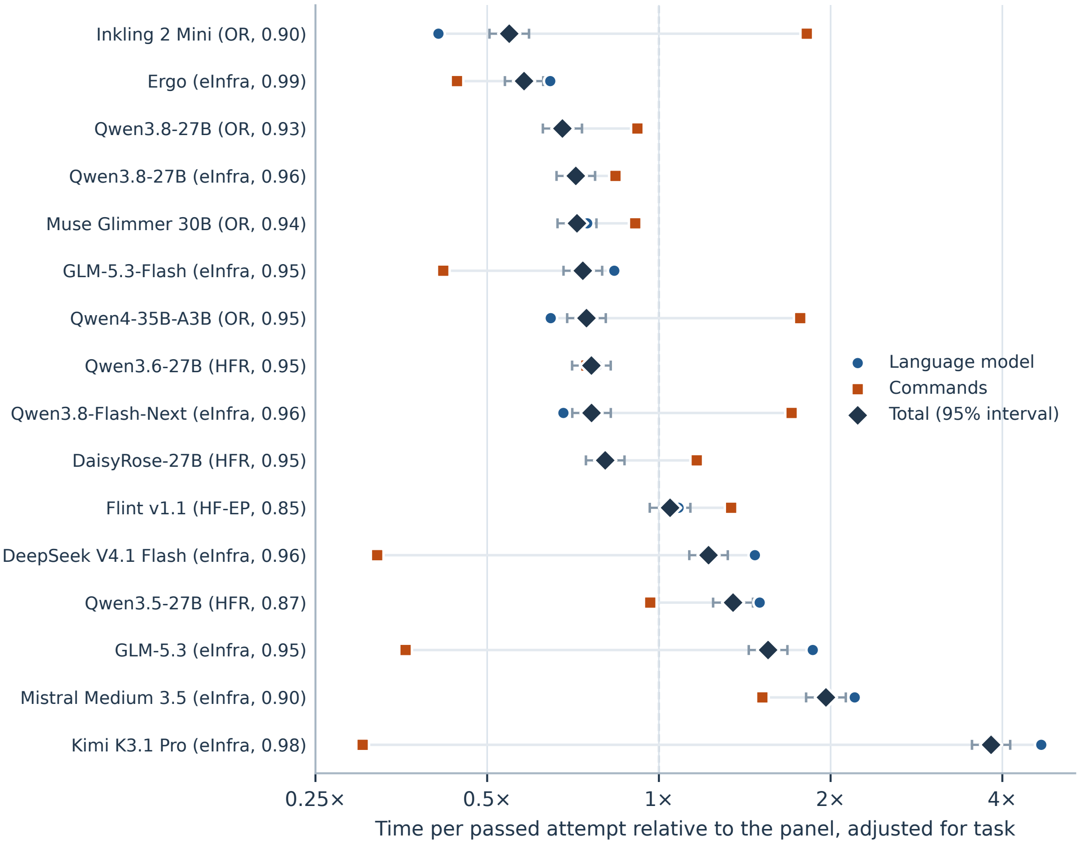


**Figure S2. Speed of the 16 configurations that passed at least 85% of attempts.** Task-adjusted times per pass are relative to the geometric mean for the 42 configurations in Figure 4 (1×). Diamonds show total time with approximate 95% confidence intervals computed for each log-time coefficient minus the mean coefficient, then exponentiated. Circles and squares show waiting for the language model and command time. Labels give the service and pass rate (Figure 4).

### 5 TASK OUTCOMES

**Table S4. Individual tasks ordered by decreasing difficulty.** Panel passes pool all counted hosted attempts. The next columns give difficulty ($b$), discrimination ($a$), and paired Inkling 2 Mini outcomes. The final column indicates whether the local agent reached the standard deadline, independently of the verifier result.

| Task identifier | Panel passes | $b$ | $a$ | Hosted Inkling | Local Inkling | Time limit |
|---|---|---|---|---|---|---|
| kmer-genome-profile | 4/157 | 3.76 | 2.06 | 0/4 | Fail | Yes |
| assembly-vs-reference-sv | 23/159 | 2.41 | 3.36 | 0/4 | Fail | Yes |
| statgen-gwas-c | 60/172 | 1.26 | 2.20 | 2/4 | Fail | Yes |
| hwe-exact-test-d | 62/159 | 1.13 | 2.62 | 3/4 | Fail | Yes |
| pwm-bidirectional-scan-d | 66/159 | 0.98 | 1.62 | 2/4 | Fail | No |
| statgen-prs-b | 76/178 | 0.78 | 1.52 | 4/4 | Fail | Yes |
| cigar-consumption-ledger-c | 73/161 | 0.71 | 1.16 | 2/4 | Fail | No |
| statgen-qc-pca-c | 79/175 | 0.68 | 1.86 | 4/4 | Fail | Yes |
| gtf-cds-integrity | 77/161 | 0.57 | 1.38 | 4/4 | Pass | No |
| vcf-diploid-consensus | 81/158 | 0.45 | 1.98 | 4/4 | Fail | Yes |
| kmer-debruijn-unitigs | 81/159 | 0.44 | 1.85 | 4/4 | Fail | Yes |
| blast-best-hit | 82/160 | 0.37 | 1.32 | 4/4 | Pass | Yes |
| deseq-median-ratio-a | 86/161 | 0.26 | 1.91 | 4/4 | Pass | No |
| vcf-multisample-qc | 88/158 | 0.21 | 2.41 | 4/4 | Pass | No |
| bam-softclip-breakpoints | 88/161 | 0.17 | 1.72 | 4/4 | Pass | Yes |
| rnaseq-featurecounts-matrix | 90/160 | 0.15 | 2.94 | 4/4 | Fail | Yes |
| vcf-trio-compound-het | 94/158 | 0.01 | 3.27 | 4/4 | Pass | Yes |
| popgen-haplotype-em | 92/160 | -0.02 | 1.40 | 4/4 | Pass | No |
| bam-pair-orientation-stats | 94/161 | -0.07 | 1.58 | 3/4 | Pass | No |
| vcf-trio-mendelian | 98/157 | -0.20 | 2.16 | 4/4 | Pass | Yes |
| gtf-utr-lengths | 98/160 | -0.21 | 1.92 | 4/4 | Pass | No |
| vcf-region-variant-density | 102/158 | -0.37 | 2.01 | 4/4 | Pass | Yes |
| ortholog-rbh-clusters | 103/160 | -0.40 | 2.28 | 4/4 | Fail | Yes |
| pileup-threshold-consensus-d | 103/160 | -0.44 | 1.70 | 4/4 | Pass | No |
| fastqc-quality-report | 104/161 | -0.45 | 2.07 | 4/4 | Pass | No |
| vcf-denovo-strict | 105/158 | -0.45 | 3.40 | 4/4 | Pass | No |
| vcf-phase-blocks | 105/158 | -0.46 | 3.07 | 4/4 | Pass | No |
| grouped-interval-union-c | 106/161 | -0.57 | 1.55 | 4/4 | Pass | No |
| gtf-to-bed | 107/161 | -0.61 | 1.64 | 4/4 | Pass | No |
| taxonomy-score-lca-d | 106/158 | -0.63 | 1.31 | 3/4 | Pass | No |
| rnaseq-tpm-top-biotype | 106/159 | -0.67 | 1.14 | 4/4 | Pass | No |
| rnaseq-sample-qc-report | 110/161 | -0.71 | 1.70 | 4/4 | Pass | No |
| rnaseq-tpm-rpkm-divergence | 107/160 | -0.73 | 1.07 | 4/4 | Pass | No |
| ortholog-synteny-blocks | 108/160 | -0.75 | 1.14 | 4/4 | Pass | No |
| vcf-to-tsv | 111/157 | -0.77 | 2.17 | 4/4 | Pass | No |
| rnaseq-deseq2-contrast | 111/160 | -0.77 | 1.92 | 4/4 | Pass | Yes |
| genotype-sample-qc-d | 110/161 | -0.78 | 1.34 | 4/4 | Pass | No |
| counts-fisher-bh-fdr | 112/161 | -0.81 | 1.86 | 3/4 | Pass | Yes |
| depth-gc-bias-correction | 112/161 | -0.84 | 1.49 | 4/4 | Pass | No |
| flagstat-report | 113/160 | -0.85 | 2.10 | 4/4 | Pass | No |
| canonical-kmer-counts-b | 112/161 | -0.87 | 1.33 | 1/4 | Pass | No |
| gtf-longest-transcript-cds | 114/161 | -0.87 | 3.23 | 4/4 | Pass | Yes |
| phylo-fitch-parsimony | 113/160 | -0.88 | 1.74 | 4/4 | Pass | No |
| gc-window-skew-c | 111/161 | -0.94 | 0.97 | 4/4 | Pass | No |
| phylo-neighbor-joining | 114/160 | -0.94 | 1.54 | 4/4 | Pass | Yes |
| reciprocal-interval-overlap-d | 118/160 | -1.09 | 1.92 | 4/4 | Pass | No |
| bam-mark-duplicates | 119/161 | -1.12 | 2.00 | 4/4 | Pass | No |
| fastq-expected-errors-nohint | 119/161 | -1.12 | 1.90 | 4/4 | Pass | No |
| hmm-viterbi-segments | 118/161 | -1.16 | 1.28 | 4/4 | Pass | No |
| pairwise-ld-r2-b | 119/160 | -1.17 | 1.59 | 4/4 | Pass | No |
| seqkit-fasta-stats | 121/159 | -1.24 | 1.82 | 4/4 | Pass | No |
| bam-depth-histogram | 121/161 | -1.26 | 1.43 | 4/4 | Pass | No |
| insert-size-stats | 123/159 | -1.49 | 1.14 | 4/4 | Fail | Yes |
| fasta-6frame-codon-counts | 131/161 | -2.03 | 0.94 | 4/4 | Pass | No |
| tpm-normalize | 137/158 | -2.06 | 1.87 | 4/4 | Pass | No |

### 6 MODELS RELEASED AFTER THE EVALUATION

After the panel was fixed, we ran four models released in December 2026 with two attempts per task, using the same agent, tasks and time limits (Table S5). The two NemoChonk previews were served by Mistral through the Hugging Face router. ThinkingCap-Qwen4-35B-A3B (an FP8 fine-tune of Qwen4-35B-A3B) and Sabi-Noema-1.5 (a modification of Qwen3.8-27B) ran on our own Hugging Face endpoints with one H200 GPU. Trials with infrastructure errors were not counted. These runs are outside every analysis in the paper and are reported only to show how newer models perform. Their raw job folders are not in the Zenodo archive and are available from the authors on request.

**Table S5. Models released after the evaluation (two attempts per task).**

| Model | Route | Total/active (B) | Passes/$n$ | % |
| --- | --- | --- | --- | --- |
| NemoChonk-Flash-422B-A24B-Preview | Mistral, HF router | 422/24 | 110/110 | 100.0 |
| NemoChonk-Nano-95B-A7B-Preview | Mistral, HF router | 95/7 | 108/109 | 99.1 |
| ThinkingCap-Qwen4-35B-A3B (FP8) | own HF endpoint | 35/3 | 105/108 | 97.2 |
| Sabi-Noema-1.5 | own HF endpoint | 27/27 | 105/110 | 95.5 |
| *For comparison, from the panel (four attempts per task)* | | | | |
| Qwen4-35B-A3B | OpenRouter | 35/3 | 210/220 | 95.5 |
| Qwen3.8-27B (e-INFRA CZ) | e-INFRA CZ | 27/27 | 211/220 | 95.9 |
| Qwen3.8-27B (OpenRouter) | OpenRouter | 27/27 | 204/220 | 92.7 |
